# Context-dependent symbiont protection against disease may increase risks of severe host mortality

**DOI:** 10.64898/2026.12.21.775850

**Authors:** I. Will, K.C. King, M.J. Whittle

## Abstract

Infectious disease can be a primary driver of severe or ‘mass’ mortality events that can devastate host populations and have rippling effects in the community. In opposition, hosts can avoid, resist, and tolerate infections through a combination of endogenous (e.g., immunity) and exogenous (e.g., defensive symbionts) defenses. However, these defenses may also be subject to environmental perturbation, for example with defensive symbionts that falter during heat stress. What remains unclear is if the loss of protection has the potential to drive severe mortality events, as understood for direct increases in infection virulence. Here, we model disease scenarios with context-sensitive defensive symbionts and ask if, following disruption of protection, host populations may suffer greater mortality than in the absence of the defender entirely. When symbionts reduce infection virulence, but allow sustained parasite transmission, protection can bolster the number of infected hosts. If protection is later stripped away, e.g., due to a heatwave event, this inflated number of infected hosts can rapidly perish – leading to greater die-offs. We found increasingly severe mortality when the infection was highly virulent but slow to transmit and protection was initially strong but sensitive to heating. Defensive symbionts (including beneficial microbiota) are widespread in nature and in use for conservation and agriculture efforts. We highlight the theoretical possibility that, in some conditions, these symbioses may backfire with rapidly changing climate and harm host populations.

## Introduction

Mass mortality events rapidly kill many individuals, threatening the suffering population and potentially creating rippling impacts through the ecosystem (Fey et al., 2019). Infectious disease has been identified as a primary cause in many (or most) mass mortality events in the wild (Fey et al., 2015). Climate change and erratic weather can set off or worsen disease in these events, highlighting shifting mass mortality risks in a changing world (Kock et al., 2018; Sanderson & Alexander, 2020). Warming, for example, can drive previously moderate infections to become extremely virulent (Hector et al., 2026; Li et al., 2024), killing upwards of 90% of hosts in the laboratory (Will et al., 2026). However, temperature does not universally shift infection outcomes, with different findings for infection virulence, load, or prevalence and varying strength of impact depending on host-parasite coevolutionary histories (Li et al., 2024; Wolmuth-Gordon et al., 2025). Beyond temperature, organisms such as pathobiont microbes can be pushed from commensal to parasite by changing conditions such as host nutrition (Drew et al., 2021; Mason et al., 2022). However, whether changing environment enhances infection virulence through modifying parasite pathogenicity, host susceptibility, or both, has not always been clearly resolved (Blackwood et al., 2026; Hamilton et al., 2021; Hector et al., 2023).

Opposing virulence, defensive symbionts can protect hosts against parasites (Gerardo et al., 2020; King & Bonsall, 2017; Martinez et al., 2016; Rafaluk-Mohr et al., 2022; Smith et al., 2025; Smith & Ashby, 2023). These defenders vary in the costs and benefits they confer, which are contextualized by the degree of parasite threat. Defensive symbionts can carry modest costs to host lifespan or fecundity (e.g., classic protective endosymbionts) (Kwiatkowski & Vorburger, 2012; Oliver et al., 2003; Weldon et al., 2020) or high costs threatening near-term mortality left unconstrained (e.g., competing ‘parasites’) (Inglis et al., 2009). In some cases, the benefits can outweigh the costs and alleviate endogenous host defense-reproduction tradeoffs (Ashby & King, 2017; Bates et al., 2021; King & Bonsall, 2017; Martinez et al., 2016; Will et al., 2025). These mutualistic interactions can increase the prevalence of the symbiont and numbers of surviving hosts (Oliver et al., 2008; Sanders et al., 2016). However, the efficacy of defensive symbionts can also depend on the environment – for example, microbial symbionts protecting hosts against macro-parasitoids and micro-pathogens can fail at high temperatures (Doremus et al., 2018; Will et al., 2026). This context dependency may shape if defenders drive net increases to individual host survival or population size.

We sought to understand if changes in context that suddenly reduce protection could lead to severe mortality events. We hypothesized that protection against virulence could facilitate host survival and disease spread, but subsequent loss of protection would subject these large infected populations to unconstrained virulence, thereby increasing mortality. Alternatively, host populations may always benefit from protection, limiting mortality and sustaining larger populations across variation in protection efficacy. We developed a simple epidemiological SI model framework describing susceptible and infected hosts before or during a heatwave event that drives loss of symbiont-mediated protection. These models tested a range of values for parasite infection traits (virulence, transmission) paired with symbiont defense traits (protection, heat-sensitivity) to understand host population impacts (size, mortality). Although we frame defense as being conferred by a single symbiont (Oliver et al., 2003; Will et al., 2026), these vertically-transmitted traits could come from microbiome communities or host genotypes (Li et al., 2026; Wolinska & King, 2009). Protection in our models was consistent with infection tolerance or by partial resistance that did not interfere with transmission. Although parasite load (i.e., the target of resistance) and transmission may often be linked (Acevedo et al., 2019; Stephenson et al., 2017), this relationship can be nonlinear and diminished past a threshold load (Stephenson et al., 2017) or decoupled by contrasting effects of parasite quality and quantity (Silva et al., 2026). In our models, the presence of a protective symbiont could increase exposure (i.e., more infected hosts) without modifying host susceptibility, although both of these factors are important for successful transmission (Sweeny & Albery, 2022).

Contrasting protected and unprotected host populations, we identified multiple potential outcomes. First, we determined if the symbiont increased or decreased host population sizes during the initial endemic equilibrium period. Then, during heatwave, we compared mortality and surviving population sizes between hosts with or without the symbiont. Shifts towards higher mortality and fewer survivors would suggest the potential for defensive symbionts to facilitate mass mortality events, which can lead to genetic bottlenecks and extinction risks (Gurgel et al., 2020; Hansen et al., 2012; Potvin et al., 2017) and disrupt trophic interactions in biological communities (Fey et al., 2019; Tye et al., 2024). As defensive symbionts have potential as key allies in conservation and agricultural goals (Daskin & Alford, 2012; Garner et al., 2016; Nguyen et al., 2025), we highlight a need for detailed understanding in these systems and thoughtful precautions against possibly rare but possibly disastrous outcomes.

## Methods

### Epidemiological model

We constructed simple continuous time SI (susceptible, infected) models to explore if historic protection against virulence could increase future mortality following loss of protection (compared to populations that were never protected). The host population dynamics were given by the coupled differential equations:

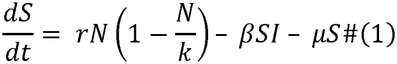

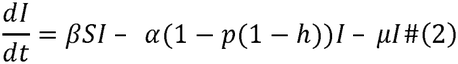

Births were density dependent, with the intrinsic birth rate (*r*) being reduced as the host population (*N*) approached the carrying capacity (*k*) (Eq. 1). New infections moved hosts from the susceptible to infected class dependent on the transmission rate (*β*) (Eq. 1, 2). All hosts died at a background mortality rate, *µ* (Eq. 1, 2). Infected individuals died from disease at a rate determined by the infection virulence (*α*) (Eq. 2). Hosts in protected populations reduce *α* by the level of protection *p* ∈ (0,1] such that virulence is reduced to zero when *p*=1 (Eq. 2). Unprotected populations had *p* = 0. We include some simplifying assumptions in protected populations: all individuals were assumed to carry the symbiont (i.e., vertical transmission), ***β*** was not modified by *p*, and the symbiont came at no cost to the host. Heat-sensitivity of the symbiont *h*∈ (0,1] describes how a later heatwave event would reduce protection, reducing protection to zero when *h*= 1. We tested parameter value combinations that produced infections with an R_0_ > 1 (basic reproductive number of the parasite), which could reach an equilibrium endemic state. Our parameter choices gave a minimum R_0_ of 1.24, at the highest virulence rate (*α*) and lowest parasite transmission rate (*β*). To explore different infection intensities, we tested a range of *α* ∈ [0.5,5] and *β* ∈ [0.00025,0.0025] values that produced R_0_ ≥ 1.24 (Fig. S1).

We derived the equilibrium number of infected and susceptible individuals prior to heating (*h*= 0) in both protected and unprotected populations (Eq. S1) and calculated their values for every combination of *α, β, p*, and *h* (n = 10,000).

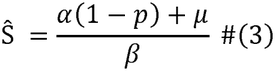

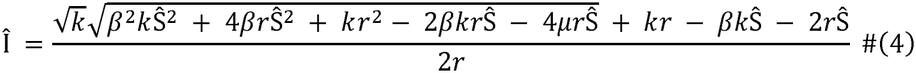

Parameters for population carrying capacity (*k* = 25,000), birth rate (*r* = 3, intermediate in the range of *α* tested), and background mortality (*µ* = 0.01, low compared to all values of *α* tested) were selected to create a feasible model and reasonable modification of these terms did not change the results qualitatively (pending a global sensitivity analysis).

From the endemic equilibria, we simulated a heatwave event, where protection was reduced. The heatwave was an acute event with total duration *t* = 1. For each population, we numerically determined the timepoint during the heatwave at which the surviving protected population was the smallest. At this timepoint, we recorded surviving population sizes and cumulative mortality since the heatwave began. As *p* was set to 0 in the unprotected populations, heatwave had no effect for these hosts. For protected populations, *h* reduced *p* during the heatwave. We identified what combinations of *h* and *p* produced more death, as well as fewer survivors, in protected populations compared to the corresponding unprotected population sharing a given pair of *α* and *β* values (i.e., the same parasite).

In this work we focused on the effect of the context (heatwaves) dependent protection alone. Although observations from the field (Kock et al., 2018) and laboratory (Will et al., 2026) indicate that infection virulence can increase with environmental change, this effect would potentially compound with reduced protection to intensify mortality events, without changing the qualitative possibility of symbiont-mediated severe mortality. Virulence can become so severe that death outpaces host generation time (Kock et al., 2018). As such, we consider our choice to not increase virulence during the heatwave to be conservative.

## Results

### Protection increases the number of infected hosts and modifies total population sizes prior to heatwave

Prior to the heatwave event, protection always led to greater equilibrium infected individuals than in unprotected populations (Fig. 1A). This effect also typically corresponded to larger host populations overall. However, with high virulence and low transmission, we found infrequent cases where protection produced smaller host populations (Fig. 1B). This population reducing effect was relatively minor (as low as 76% of the unprotected population size). Mortality and sickness induced population size increases have been described theoretically and empirically, often underpinned by density dependent dynamics and changes in host resource consumption or replication (Abrams, 2009; Jaramillo et al., 2022; Penczykowski et al., 2022). More often, in our simulations, protection increased population sizes (up to 620%) (Fig. 1B).

**Figure 1.**
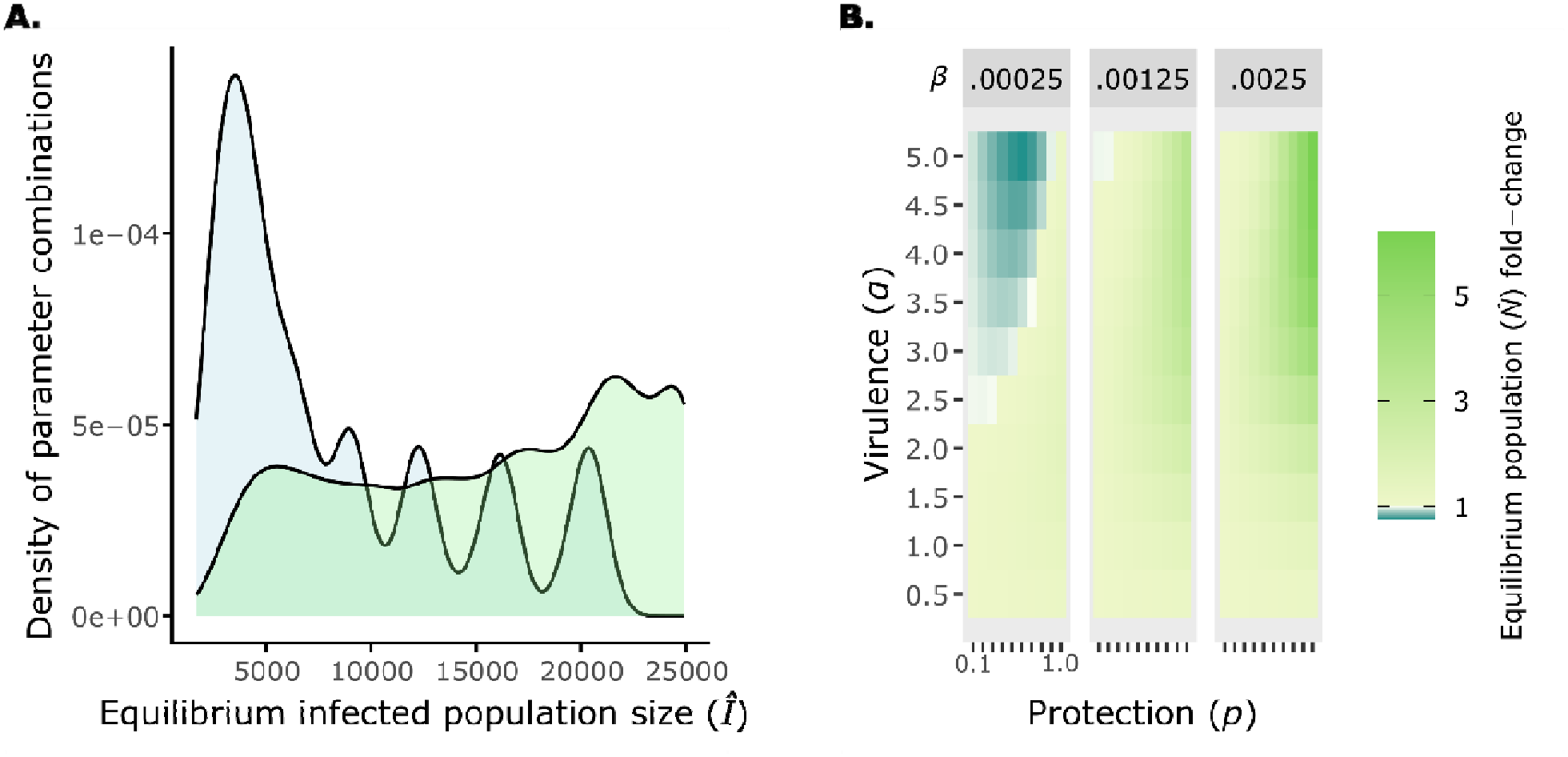
Protection always increased the number of infected hosts and usually increased the total population size, during the pre-heatwave endemic period. **A**. Protection (green) always supported larger infected numbers at equilibrium, including above levels ever observed in unprotection populations (blue). **B**. Fold-change differences of protected against unprotected equilibrium total population sizes, across low, medium, and high transmission (facets). Protection more often led to large gains in population size (fold-change > 1, green), but also could reduce population size (fold-change < 1, blue). Low transmission, high virulence, and moderate protection led to reductions in host population prior to heating.

### Historic protection and subsequent breakdown can increase mortality

The elevated number of infected hosts at equilibrium (Fig. 1A) could lead to larger die-offs following heatwave (i.e., reduction of protection) than in unprotected populations. Protection-enhanced mortality occurred most frequently and severely when transmission was low and virulence, protection, and heat-sensitivity were high (Fig. 2). Strong protection (high ) facilitated widespread maintenance of infections that were otherwise slow to transmit (low ) and rapidly killed their hosts (high ). High heat-sensitivity (high ) then allowed previously constrained virulence potential to be released and drive severe mortality events. When severe enough, these mortality events could shift protected populations from being larger than the unprotected equivalent to smaller during the heatwave (Fig. 3). In cases where protection limited the population size before heating (Fig. 1), surviving populations always remained smaller during the heatwave.

**Figure 2.**
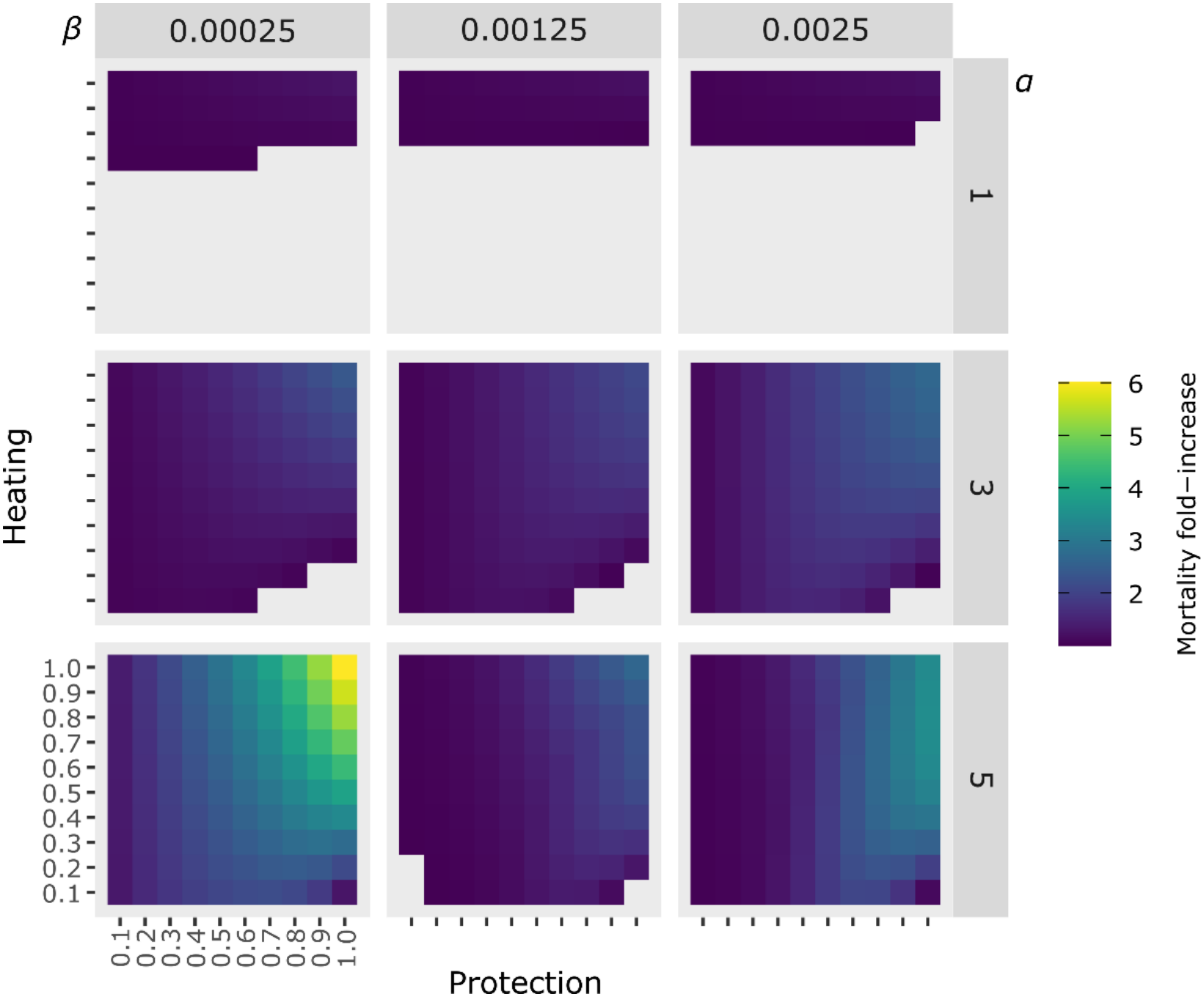
Increased mortality during heatwave in protected populations was most severe with low transmission, high virulence, high protection, and high heat sensitivity. Gray cells indicate that protection did not lead to an increased mortality event. Transmission facets (columns) are the lowest, middle, and highest values tested. The middle virulence facet was selected to be equal to the intrinsic growth rate ( =3) with ± 2 for low and high values (rows).

**Figure 3.**
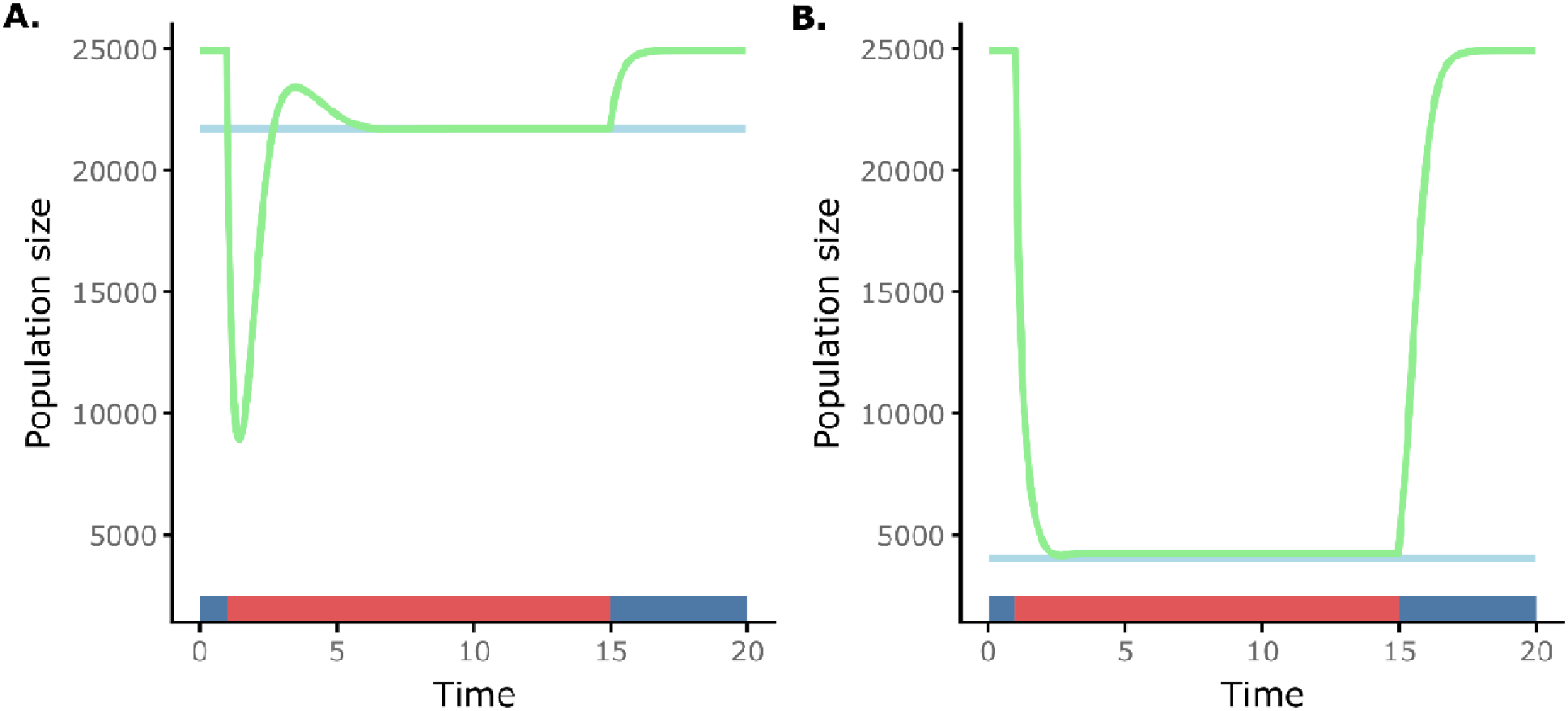
Example changes in populations during heatwave where severe mortality could reduce the surviving population size and/or kill many hosts. **A.** The scenario where protection led to a smaller surviving population and had the greatest fold-increase in mortality between the protected (green line) and unprotected population (blue line). Both populations were initially large (near carrying capacity with protection allowing a larger population. However, heatwave (red bar) mortality was sufficiently severe to disadvantage the protected population. Outside of the heatwave event (blue bar), the population reached an equilibrium size reflective of functional protection. Parameters:,,, . **B**. The scenario where protection maintained a larger surviving population and had the greatest fold-increase in mortality between protected and unprotected populations. The unprotected population was subject to highly virulent and rapidly transmitting infection, suppressing the unprotected population below levels ever reached by the protected population, despite great mortality during heatwave. Parameters:,,, . Both outcomes shared the highest virulence and protection tested, but differed by the lowest (**A**.) or highest **(B**.) transmission and complete (**A**.) or partial (**B**.) heat-sensitivity. Unprotected populations do not change over time because they begin at equilibrium and are unaffected by the heatwave, which only modifies the efficacy of protection. We depict long heatwaves (t = 14) here to visualize progression over time, unlike the primary results that limited heatwaves to acute events with maximum durations of t =1.

## Discussion

Records of mass mortality events in nature have often implicated infectious disease coupled with additional stressors (Carella et al., 2019; Fey et al., 2015; Kock et al., 2018; Sanderson & Alexander, 2020). Natural host-parasite systems are subject to environmental disturbance (e.g., heatwaves) with additional community-ecology interactions of third-party symbionts, which may coinfect or defend hosts, that are also sensitive to environmental change (Doremus et al., 2018; Will et al., 2026). Using a mathematical theory framework, we identified scenarios where protective symbionts could increase the risk of severe mortality events rather than, more intuitively, reduce this the risk. Increasingly severe mortality indicates processes that possibly produce ‘mass mortality’ events in the wild.

Parasite infections with high virulence and low transmission most commonly and most greatly increased mortality during heatwave (i.e., reduced protection). In our model, protection did not alter transmission, thereby facilitating the survival of infected hosts and enhanced transmission of an otherwise potent, but slowly spreading, parasite. Conversely, unprotected hosts would rapidly die after infection, limiting transmission and the equilibrium number of infected individuals in the population. Essentially, protection relieved the constraints of parasite virulence-transmission tradeoffs (Anderson & May, 1982). Although, a conclusive understanding on the generalizability the virulence-transmission tradeoff and how it interacts with other life-history traits (e.g., routes of infection or disease symptoms that modify transmission) remains an active empirical goal (Acevedo et al., 2019; Alizon & Michalakis, 2015; Leggett et al., 2017). High virulence-low transmission infections can sometimes occur in spillovers or outbreaks from reservoir populations such as with rabies (Lembo et al., 2008) or Nipah virus (Shahin, 2026). Nipah virus, for example, has an estimated R_0_ < 1 among humans, indicating that establishment of endemic disease is improbable. Less extreme, all parameter combinations in our work were chosen such that R_0_ was > 1, allowing populations to achieve an endemic level of infection at equilibrium. Although, scenarios that originate from a spillover could conceivably also increase mortality with protection, whereby protection attenuates virulence and allows temporary, spreading infections until heating (i.e., loss of protection). Regardless of whether the initial infections were an ‘old’ endemic or a recent attenuated-spillover, breakdown of protection can rapidly release previously constrained virulence over an inflated number of infected hosts.

Symbiont protection that was initially strong but heavily degraded by heating increased the frequency and severity of mortality events during heatwave. This protection-heating combination operated in conjugation with high virulence and low transmission parasite infections (see above) to produce the largest increases in mortality in simulations with maximum virulence, protection, and heat sensitivity, and minimum transmission. A critical aspect of our simulations was heat-sensitivity of protection. Context-dependent protection has been observed in multiple systems, including examples of temperature-dependent symbiont mediated protection. For example, a microbial symbiont can halt parasitoid development and allow their host aphid to survive (Doremus et al., 2018). However, warming often inhibited protection, leaving only endogenous host defenses and increasing the odds of successful parasitoid development (killing the host) (Doremus et al., 2018). Microbe-microbe interactions can also produce protection, reducing loads of a parasite rather than an all-or-nothing resistance interaction typical of parasitoid infections. Work in nematode hosts with coinfecting microbial congeners showed protection based on microbial competition (Will et al., 2026). However, dramatically increased infection virulence and reduced symbiont-mediated protection led to mass mortality (Will et al., 2026). Our work here conservatively focuses on loss of defense alone, however, the addition of heating-enhanced virulence would presumably further increase the severity of the modeled mortality events.

Severe mortality, where protected populations had larger heatwave die-offs than unprotected ones, were capable of reducing surviving population sizes below that of unprotected populations. This dynamic suggests that protection could push populations into mass mortality events in nature, otherwise avoided in unprotected populations. Protection may therefore increase risks of bottlenecks and local extinctions. Bottlenecks reduce genetic diversity, possibly fixing or purging alleles and increasing population ‘lag load’ behind changing selection pressures (e.g., environment), thereby limiting evolutionary potential of surviving populations (Hansen et al., 2012). Rapid losses of such diversity following extreme climatic events (e.g., heatwaves or wildfires) have been observed in multiple systems, from seaweed (Gurgel et al., 2020) to frogs (Potvin et al., 2017). These catastrophes can also drive selection, plastic responses, and shifts in recruitment without immediate, extreme losses of genetic diversity (Fifer et al., 2026; Hansen et al., 2012; Schiebelhut et al., 2023). However, mass mortality events have important ecological impacts outside of host population dynamics. In our model, we observed many cases where protection increased mortality without shrinking the survivor numbers below that of unprotected populations. These scenarios still point to an important outcome in which the absolute number of dead hosts have increased. The trophic level and ecological function of the infected hosts can have knock-on effects following large die-offs (Fey et al., 2019). Severe mortality not only eliminates live hosts in a community, these events also add dead hosts to the ecosystem (i.e., nutrients) (Fey et al., 2019; Tye et al., 2024). These combined effects of severe mortality can have ecological repercussions that are distinct from host removal or nutrient pulses alone, such as with predator (hosts) die offs leading to both reduced top-down (predation) and increased bottom-up (nutrients) effects on the food web and community composition (Tye et al., 2024). Mass accumulation of carcasses can also serve as a wellspring of additional disease, especially if keystone scavengers are lacking (Santangeli et al., 2025). The ecological and conservation impacts of severe mortality events thus reflect both reduced population size (e.g., trophic interactions, evolutionary potential) and numbers of dead (i.e., carcass biomass). Defensive symbionts have the potential to both reduce and exacerbate the outcomes of both.

Proposals for integrating symbionts in conservation efforts and agriculture may need to consider potential harms following environmental change. For example, microbial protectors have attracted interest in conservation efforts for amphibians against chytrid fungus (Bletz et al., 2013; Garner et al., 2016) or coral diseases (Teplitski & Ritchie, 2009) and probiotic enhancement of various host species in agriculture (Nguyen et al., 2025) or aquaculture (Mohapatra et al., 2013). There is a clear awareness of the potential for mutualists or commensals to become parasitic themselves or simply fail to provide benefit following environmental disturbance (Daskin & Alford, 2012). However, perhaps more hidden, we describe a scenario where past benefits (i.e., host survival) build up a latent threat that is released upon symbiont failure. We modeled a form of protection that is largely in line with tolerance (but not explicitly to the exclusion of certain forms of moderate resistance). Theory on host tolerance has predicted the fixation of host tolerance traits when tolerance creates positive feedback between improved individual fitness, increased spread of the parasite, and therefore, strong selection due to higher infection prevalence (Read et al., 2008; Roy & Kirchner, 2000). However, fixation of tolerance traits may not serve host populations in the long-term. Tolerance can select for, or at least permit the persistence of, increasingly pathogenic parasites as observed in poultry with leaky Marek’s disease vaccines (Read et al., 2015) and described in theory on tolerance-conferring symbionts (Smith & Ashby, 2023) and different modes of host tolerance (Miller et al., 2006). Coupled with a sudden loss of protection, tolerance-conferring symbionts may place their hosts in the precarious position of dealing with parasites evolving increasing pathogenicity (Smith & Ashby, 2023) and risk of sudden release of high virulence infections across a large swath of the population. Even if rare, for species of concern, mass mortality (i.e., ≥ 90%) likely has the capacity to be devastating.

The potential for the protective symbioses to backfire on a host population, as we have modeled it, can be applied more broadly. That is, the vertically transmitted and context-sensitive ‘defensive symbiont’ could represent other forms of protection that share those key qualities of transmission and sensitivity. For example, complex microbiota communities may be vertically transmitted, rather than a single symbiont (Li et al., 2026). Or, protection could be an element of endogenous defense conferred by host genotype, with no symbiont required (Mitchell et al., 2005; Wolinska & King, 2009). Similarly, heatwaves exemplified our changing context, but other factors that change rapidly and affect the entire host population offer plausible mechanisms that reduce protection – e.g., cooling or other climate effects, nutrition, or pollutants. Regardless of the specific scenario, threats of severe mortality may increase with the combination of three fundamental elements: virulent slow-spreading disease, protection that permits parasite transmission, and context-sensitivity of protection.

## Acknowledgements

We would like to thank Laurinne Balstad for helpful discussions mathematical modeling approaches.

## Author contributions

IW and MJW conceptualized the model and developed the analyses. IW wrote the initial draft with revisions and interpretations contributed by all authors. Funded was provided by a Natural Sciences and Engineering Research Council (NSERC) Canada Excellence Research Chair awarded to KCK.

## Data availability

No data was collected. Code available upon peer-reviewed publication.

## Supplemental Information

**Figure S1.**
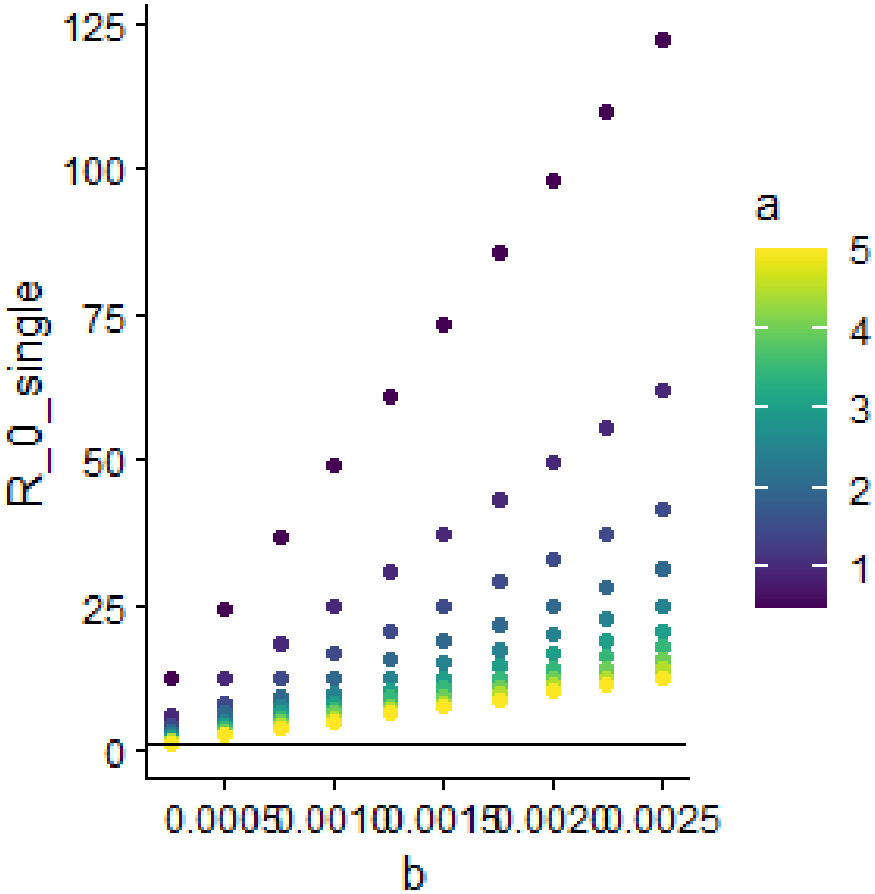
Chosen parameters ensured an endemic infection in unprotected populations with R_0_ > 1. We calculated R_0_ as: *βk*(1 - *µ/r*)/(*µ* + *α*). For protected populations, *p* reduced *α*, such that R_0_ increased and also always produced an endemic infection. R_0_ = 1 is shown with the horizontal line.

**Equation S1. The equilibrium solutions for susceptible and infected host numbers**. As Eq. 3-4 in the main text, but substituting the solution of Ŝ into the solution for 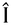.

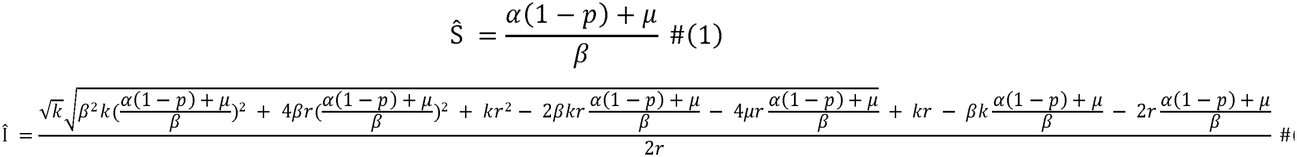

